# Egg-cell-specific expression of *OsBBM2* and *OsBBM3* reveals a conserved capacity to induce parthenogenesis among rice *BBM* paralogs

**DOI:** 10.64898/2026.12.03.771229

**Authors:** Rasheeba Iqbal, Arnaldo Jesus Rios-Cruz, Revathi Ponnuswamy, Myeong-Je Cho, George Austin, Imtiyaz Khanday

**Affiliations:** Department of Plant Sciences, University of California, Davis, CA, USA; Innovative Genomics Institute, University of California, Berkeley, CA, USA

**Author notes:** To whom correspondence should be addressed: Dr. Imtiyaz Khanday Department of Plant Sciences, University of California, Davis, CA, USA, 95616. These authors contributed equally to this work (Rasheeba Iqbal, Arnaldo Jesus Rios-Cruz).

**Keywords:** *BABY BOOM* (*BBM*) genes, parthenogenesis, haploid induction, synthetic apomixis, rice (*Oryza sativa*), functional conservation

## Abstract

Members of the BABY BOOM (BBM) transcription factor family regulate plant embryogenesis and can trigger parthenogenesis when ectopically expressed in egg cells. In rice, male gamete expression of *BBM* genes is required for embryo initiation. While *OsBBM1, OsBBM2*, and *OsBBM3* redundantly regulate zygotic embryogenesis, *OsBBM4* contributes only to male expression requirement. Although all four rice *BBM* genes are closely related paralogs, haploid induction had previously been demonstrated only for *OsBBM1* and *OsBBM4*, whereas *OsBBM2* and *OsBBM3* were reported to lack the capacity to induce parthenogenesis. Here, we expressed *OsBBM2* or *OsBBM3* in rice egg cells and recovered haploid progeny from multiple independent lines expressing either gene. Haploid induction frequencies varied substantially among lines, reaching 25.3% for *OsBBM2* and 28% for *OsBBM3*. Flow-cytometry confirmed haploid DNA content of the recovered progeny, which exhibited reduced height, smaller panicles, spikelets, and floral organs, and indehiscent anthers. The recovery of haploids from multiple independent lines demonstrates that both *OsBBM2* and *OsBBM3* can initiate embryo development without fertilization when expressed in rice egg cells. These findings reconcile the overlapping embryogenic functions of rice *BBM* paralogs with the contrasting results of previous ectopic-expression studies and establish parthenogenesis-inducing capacity as a conserved property of the rice *BBM* family. They also expand the genetic toolkit for haploid induction and for engineering clonal seed production through synthetic apomixis.

**Key Message:** Egg-cell-specific expression of either *OsBBM2* or *OsBBM3* induces parthenogenesis and produces haploids at frequencies of up to 28%, expanding the genetic toolkit for doubled-haploid breeding and synthetic apomixis.

## Introduction

In flowering plants, embryogenesis begins after fusion of the egg and sperm cells, which activates the quiescent egg and initiates the transition to zygotic development. The molecular regulators that initiate the embryogenesis program in plants remain poorly understood. Members of the BABY BOOM (BBM) family of transcription factors have emerged as central regulators of plant embryogenesis (Khanday and Sundaresan 2021). *BBM* genes are widely conserved across monocot and eudicot plants but have undergone lineage-specific duplication and diversification (Chahal et al. 2022). They belong to the AINTEGUMENTA-LIKE (AIL) subgroup of the large APETALA2/ETHYLENE-RESPONSIVE FACTOR (AP2/ERF) transcription-factor family and contain two conserved AP2 DNA-binding domains (Horstman et al., 2014; Dipp-Álvarez and Cruz-Ramírez 2019). In addition to regulating zygotic embryogenesis, the ability of *BBM* genes to promote cell proliferation, pluripotency, and somatic embryogenesis has made them important both for understanding developmental reprogramming and for improving plant transformation and regeneration (Boutilier et al. 2002; Passarinho et al. 2008; Khanday et al. 2019, 2023)

Rice genome encodes for four *BBM* genes, *OsBBM1, OsBBM2, OsBBM3*, and *OsBBM4* and they have been shown to redundantly regulate embryogenesis (Khanday et al. 2019, 2023). The expression of *BBM* genes is tightly regulated during reproduction. None of the genes are expressed in the unfertilized egg cell, thereby preventing premature activation of embryogenesis (Anderson et al. 2013, 2017; Khanday et al. 2019, 2023). All the four rice *BBM* genes are expressed in male gametes, while *OsBBM1, OsBBM2*, and *OsBBM3* are expressed after fertilization in the zygote; *OsBBM4* is not readily detected in the zygote (Anderson et al. 2013, 2017; Khanday et al. 2019, 2023). *OsBBM1* is initially expressed from the paternal allele only in the zygote after fertilization and subsequently becomes biallelic, consistent with its ability to activate its own expression (Khanday et al. 2019, 2023). Thus, while *OsBBM1, OsBBM2* and *OsBBM3* redundantly regulate embryo development, *OsBBM4* only contributes to male expression requirement (Khanday et al. 2023). The requirement for paternal expression of *BBM* genes is further demonstrated by electrofusion of isolated wild-type and *bbm1 bbm2 bbm3* mutant gametes, with zygotes inheriting mutant paternal alleles showing arrested or delayed development (Akter et al. 2025). Together, these studies support a model in which male gametes deliver *BBM*s during fertilization that releases the egg from developmental quiescence and initiate embryo development program (Khanday and Sundaresan 2021).

A striking property of *BBM* genes is their ability to induce parthenogenesis or embryo development from unfertilized egg cells when ectopically expressed in them. Several *BBM* genes from different species have been shown to induce parthenogenesis when expressed in the same or a different species including *Pennisetum squamulatum ASGR-BBML* in rice and maize (Conner et al. 2017), rice *BBM1* (Khanday et al. 2019), *PsASGR-BBML* in tobacco (Zhang et al. 2020), foxtail millet *BBMs* (Chahal et al. 2022), *B. napus BBM* in Arabidopsis (Chen et al. 2022), maize *BBM1* and *BBM2* (Qi et al. 2023; Skinner et al. 2023), and sweet potato *BBM* (Song et al. 2025). BBM-induced parthenogenesis provided one of the principal developmental components required for engineering synthetic apomixis (Khanday et al. 2019). When the *MiMe* (*Mitosis Instead of Meiosis*) genotype that produces unrecombined, unreduced gametes was combined with the egg-cell specific expression of *OsBBM1*, diploid clonal progeny retaining genome-wide parental heterozygosity were produced (Khanday et al. 2019). Parthenogenesis induced by several other genes when combined with *MiMe* to engineer apomixis have now been produced (reviewed in Reed et al. 2025). *BBM*-mediated parthenogenesis has therefore become both a model for fertilization-independent embryo initiation and a foundation for engineering clonal seeds.

Whether parthenogenetic competence is shared among all *BBM* genes, however, has remained unresolved. For example, in rice, the demonstrated functional redundancy of *OsBBM1, OsBBM2*, and *OsBBM3* during zygotic embryogenesis (Khanday et al. 2019, 2023) predicts that their encoded proteins should have similar developmental potential when expressed in the same cellular context. This expectation is reinforced by the fact that *BBM* genes from both eudicot and monocot plants are able to induce somatic embryogenesis and when expressed in egg cells can induce parthenogenesis (Boutilier et al. 2002; Khanday et al. 2019, 2023; Chen et al. 2022; Reed et al. 2025). However, in apparent contrast to this, when *OsBBM2, OsBBM3*, and *OsBBM4* were expressed in the rice egg cells, haploid progenies were recovered only from *OsBBM4*-expressing plants (Wei et al. 2023). These results suggested that rice *BBM* paralogs, although shown to be functionally redundant during zygotic embryogenesis, differ in their capacity to induce parthenogenesis. These results create an important discrepancy between genetic and ectopic-expression evidence. Yet, studies in both monocots and eudicots show that a negative ectopic-expression result cannot by itself establish intrinsic biochemical divergence.

Although *OsBBM1, OsBBM2*, and *OsBBM3* function redundantly during zygotic embryo development (Khanday et al. 2019; 2023), previous egg-cell-expression experiments recovered haploids with *OsBBM1* and *OsBBM4* but not with *OsBBM2* or *OsBBM3* (Wei et al. 2023). It therefore remained unclear whether *OsBBM2* and *OsBBM3* intrinsically lacked parthenogenesis-inducing capacity. Here, we tested whether *OsBBM2* and *OsBBM3* possess the capacity to initiate parthenogenesis. We show that expression of either *OsBBM2* or *OsBBM3* in rice egg cells, driven by the egg cell specific *DD45* promoter (Steffen et al. 2007) is sufficient to induce parthenogenesis and produces haploid progeny. These results reconcile ectopic parthenogenesis with the previously demonstrated genetic redundancy of *OsBBM1, OsBBM2*, and *OsBBM3* and show that parthenogenetic competence is a shared property of these embryogenic transcription factors rather than an activity restricted to *OsBBM1*. Together with evidence from phylogenetically distant monocot and eudicot *BBMs*, our findings support a model in which apparent functional differences among *BBM* genes arise primarily through regulation, dosage, and developmental context, while the encoded proteins retain overlapping capacities to activate embryogenesis.

## Materials and methods

### Plant material and growth conditions

Rice (*Oryza sativa* L. ssp. *japonica*) cultivar Kitaake was used for all the experiments in this study including transformations and as the wild-type control. Wild-type and transgenic seeds were germinated on half-strength Murashige and Skoog (MS) medium containing 1% sucrose and 0.3% Phytagel (Murashige and Skoog 1962; Khanday et al. 2019). Seedlings were maintained in a growth chamber for 12-15 days under a 16-h-light/8-h-dark photoperiod at 25 °C. They were subsequently transferred to soil and grown to maturity in a greenhouse in Davis, California.

### Construction of the *OsBBM2* and *OsBBM3* egg cell-expression vectors

The cDNAs of *OsBBM2* and *OsBBM3* were PCR-amplified from total RNAs isolated from rice embryos from Kitaake cultivar collected at 3-5 days after pollination stage, a developmental stage at which both the genes are expressed during early zygotic embryogenesis. Total RNA was extracted using the RNAqueous-Micro Kit (Invitrogen). For on-column DNase treatment, 5 µL of DNase I (Qiagen) was applied directly to the column and incubated at 37 °C for 20–30 min. RNA concentration was determined using a NanoDrop spectrophotometer, and cDNA was synthesized using the iScript cDNA Synthesis Kit (Bio-Rad) according to the manufacturer’s instructions. PCR amplifications were carried out with Phusion High-Fidelity DNA Polymerase (New England Biolabs), with an annealing temperature of 56 °C. Both the cDNAs were amplified in 3 three fragments with different primer combinations (Fig. S1a and S1b; Table S1) and then joined at unique restriction sites. *OsBBM2* was joined at *SacII* and *AscI* sites and *OsBBM3* at *SalI* and *AfeI* sites. The assembled full length CDSes were cloned downstream of the Arabidopsis *DD45/EC1*.*2* egg cell-specific promoter (Steffen et al. 2007) and upstream of the nopaline synthase terminator in a *pCAMBIA 2300* binary vector backbone. All the promoter, coding and terminator junctions and sequences were verified by Sanger sequencing. The resulting constructs were designated *pDD45::OsBBM2* and *pDD45::OsBBM3*. These constructs were transformed into rice calli and selected on a G418 containing media.

### Rice transformation and identification of transgenic lines

The *pDD45::OsBBM2* and *pDD45::OsBBM3* constructs were introduced into *Agrobacterium tumefaciens* strain EHA105. Transgenic plants were generated as previously described (Karavolias et al. 2023), with modifications, at the Plant Genomics and Transformation Facility at the Innovative Genomics Institute, University of California, Berkeley. Dehulled mature Kitaake seeds were placed on callus induction medium containing N6 salts and vitamins (Chu et al. 1975), 30 g/L maltose, 0.1 g/L myo-inositol, 0.3 g/L casein enzymatic hydrolysate, 0.5 g/L L-proline, 0.5 g/L L-glutamine, 2.5 mg/L 2,4-D, 0.2 mg/L BAP, 5 μM CuSO_4_, and 3.5 g/L Phytagel (pH 5.8). Embryogenic calli were infected with *Agrobacterium* and subsequently placed on sterile filter paper before being transferred to co-cultivation medium containing N6 salts and vitamins, 30 g/L maltose, 10 g/L glucose, 0.1 g/L myo-inositol, 0.3 g/L casein enzymatic hydrolysate, 0.5 g/L L-proline, 0.5 g/L L-glutamine, 2 mg/L 2,4-D, 0.5 mg/L thiamine, 100 μM acetosyringone, and 3.5 g/L Phytagel (pH 5.2). The infected calli were incubated in the dark at 21 °C for 3–4 days. Transformed calli were selected on medium containing G418, and regenerated plantlets were subsequently transferred to soil and acclimated to greenhouse conditions. Plants regenerated from separate transformed calli were considered independent T0 transformation events. Transgene integration was confirmed by PCR using primers specific to *NptII* selectable-marker (Fig. S1c). Primer sequences are provided in Table S1. Transgene-positive T0 plants (Fig. S1c) were grown to reproductive maturity, allowed to self-pollinate and make seeds.

### Screening of haploid progeny

Mature T1 seeds were harvested separately from each independent T0 plant. Seeds were dehulled, surface sterilized, and germinated on half-strength MS medium. Transgenic seeds were germinated on media containing 50 mg/L G418. Germinated seedlings were transferred to soil and grown in the greenhouse until maturity under the conditions described above. Eleven independent *pDD45::OsBBM2* lines and ten independent *pDD45::OsBBM3* lines were evaluated. T1 progeny were initially screened for phenotypes commonly associated with haploidy in rice, including reduced plant height, shorter and narrower leaves, smaller panicle size, and smaller spikelets and floral organs. The ploidy of putative haploids was subsequently determined by flow cytometry.

Haploid induction frequency was calculated independently for each T0 line as follows:

Haploid induction frequency (%) = (number of haploids/total number of T1 transgene positive progeny) × 100.

When two (twin) or three (triplet) seedlings emerged from a single seed, they were considered products of a single induction event. For the calculation of haploid induction frequency, multiple seedlings of the same ploidy originating from one seed were counted only once. If the seedlings included both haploid and diploid individuals, the seed was scored as producing one haploid and one diploid individual. A transgenic line was classified as haploid-inducer when at least one flow-cytometry-confirmed haploid was recovered among its T1 progeny. Only lines from which T1 seedlings were successfully established were included when calculating the proportion of independent T0 lines that produced haploids (Tables 1 and 2).

**Table 1.** Haploid induction frequency in T1 generation in *DD45::OsBBM2:NOSt (OsBBM2*-ee) lines.

| **Line#** | **No. of plants tested** | **No. of twins/triplets** | **No. of haploids** | **% Haploids** |
|---|---|---|---|---|
| **2** | 48 | 4/0 | 10 | 20.8 |
| **4** | 28 | 0/0 | 0 | 0 |
| **5** | 40 | 0/0 | 0 | 0 |
| **6** | Seeds did not germinate |  |  |  |
| **7** | 60 | 0/0 | 0 | 0 |
| **10** | 71 | 6/0 | 18 | 25.3 |
| **11A** | 65 | 9/2 | 16 | 24.6 |
| **14** | 29 | 0/0 | 1 | 3.44 |
| **19C** | 28 | 1/0 | 3 | 10.7 |
| **19D** | 32 | 0/0 | 0 | 0 |
| **21** | 13 | 0/0 | 0 | 0 |

**Table 2.** Haploid induction frequency in T1 generation in *DD45::OsBBM3:NOSt (OsBBM3*-ee) lines.

| **Line#** | **No. of plants tested** | **No. of twins/triplets** | **Total Haploids** | **% Haploids** |
|---|---|---|---|---|
| **3** | 84 | 1/0 | 2 | 2.38 |
| **4** | Seeds did not germinate |  |  |  |
| **5A** | Seeds did not germinate |  |  |  |
| **9A** | 32 | 2/0 | 3 | 9.37 |
| **12B** | 79 | 0/0 | 0 | 0 |
| **16** | 33 | 4/0 | 7 | 21.21 |
| **17** | 47 | 7/0 | 12 | 25.53 |
| **18** | 25 | 3/2 | 7 | 28 |
| **20A** | 42 | 0/0 | 0 | 0 |
| **21A** | Seeds did not germinate |  |  |  |

### Flow-cytometric determination of ploidy

Nuclear DNA content was measured using young leaf tissue collected from putative haploid and control plants. Nuclei were isolated by chopping leaf tissue in Galbraith buffer as previously described (Galbraith et al. 1983; Khanday et al. 2019). The isolated nuclei were stained with propidium iodide at a final concentration of 40 µg mL^−1^ and analyzed using a CytoFLEX flow cytometer (Beckman Coulter Life Sciences, USA), and approximately 2,500–16,600 events were acquired per sample using CytExpert software, version:2.6.0.105 (Beckman Coulter Life Sciences). Leaf tissue from a wild-type plant of known ploidy were analyzed alongside the test samples as a reference standard for establishing instrument settings and identifying the expected DNA-content peaks. Nuclei were gated on a forward-scatter (FSC) versus side-scatter (SSC) plot to exclude debris. Events were then gated on an allophycocyanin (APC) versus ECD (R-phycoerythrin–Texas Red-X) fluorescence-channel plot to exclude autofluorescent background. Propidium iodide (PI) fluorescence was subsequently displayed as an ECD signal-area (ECD-A) histogram, and sample ploidy was determined by comparing the positions of the DNA-content peaks with those of the wild-type reference.

### Determination of parental origin of haploid progeny

The *pDD45::OsBBM2* line 10 was used as the female parent and pollinated with homozygous *OsBBM1-GR* line 5 carrying a translational fusion of *OsBBM1* with the rat glucocorticoid receptor domain (Khanday et al. 2019, 2023). The *GR* sequence served as a dominant paternal marker. Progeny seeds were germinated and seedling ploidy was determined by flow cytometry. Genomic DNA was isolated from seedlings from selected twins and individual haploid and diploid progenies, and the *OsBBM1-GR* fusion fragment was amplified using primers specific to the *OsBBM1-GR* junction. Amplification of the endogenous *OsREC8* locus served as an internal control for genomic DNA quality. Primer sequences are provided in Table S1.

### Microscopy and image capture

The imaging procedures followed those described previously (Khanday et al. 2023). Images of spikelets and dissected floral organs were acquired using a Zeiss Stemi SV11 stereomicroscope equipped with an AxioCam HRC camera. AxioVision version 4.8 (Zeiss) was used for image acquisition and processing. Whole plants and panicles were photographed using a Canon PowerShot SX60 HS digital camera. Final multipanel figures were assembled using Adobe Photoshop (Adobe Inc., San Jose, CA, USA).

## Results

### Egg-cell-specific expression of *OsBBM2* and *OsBBM3* produces haploid progeny

To determine whether *OsBBM2* and *OsBBM3* can initiate embryo development in the absence of fertilization, the *pDD45::OsBBM2* and *pDD45::OsBBM3* expression cassettes (hereafter *OsBBM2*-ee and *OsBBM3*-ee, respectively; ee denotes egg cell expression) were independently transformed into the rice inbred cultivar Kitaake (see materials and methods). Eleven independent T0 lines carrying *pDD45::OsBBM2* were generated (Table 1). The T0 plants were grown to reproductive maturity, seeds were harvested and T1 progeny were screened for haploid induction. Among the 11 *OsBBM2*-ee lines, none of the T1 seed from line 6 germinated. Lines 4, 5, 7, 19D and 21 did not produce any haploid progeny. However, five lines - 2, 10, 11A, 14 and 19C - produced haploid progeny (Table 1). The haploid-induction frequencies ranged from ∼3.5 to 25%. Thus, 50 % (5/10) of the independent *OsBBM2*-ee T0 lines for which seeds germinated produced at least one haploid offspring. The highest induction frequency was observed in line 10, which produced 18 haploids among 71 progenies screened (25.3%). Each twin or triplet, if consisted of only haploid seedlings, was counted as a single haploid induction event (see materials and methods).

Haploid progeny were also recovered from five of the 10 independent *OsBBM3*-ee lines. Harvested T1 seeds did not germinate for lines 4, 5A and 21A (Table 2). No haploids were observed among the T1 progeny screened from *OsBBM3*-ee lines 12B and 20A (Table 2). Lines 3, 9A, 16, 17 and 18 produced haploids at frequencies ranging from ∼2.3 to 28 % (Table 2). Therefore, ∼71.4 % (5/7) of the independent *OsBBM3*-ee T0 lines for which T1 seeds germinated displayed haploid-induction. Line 18 showed the highest frequency, producing 7 haploids among 25 progenies analyzed (28 %; Table 2). Thus, across the two constructs, 10 of the 17 independent transgenic events (58.8%) for which T1 seeds germinated, produced at least one haploid plant. The recovery of haploid progeny from multiple independent lines for each construct supports that the phenotype was reproducibly associated with egg-cell-specific expression of either *OsBBM2* or *OsBBM3*.

To investigate the cause of failure of germination in T1 seeds from *OsBBM2*-ee line 6 and *OsBBM3*-ee lines 4, 5A and 21A, we germinated seeds from these lines on half strength MS media containing G418 or on control media without G418 (see materials and methods). These lines were confirmed to be transgene positive by genotyping PCRs (Fig. S1b). All the seeds from these lines germinated on media without G418, indicating normal embryo and seed development; however, none of the seeds on media containing G418 germinated (Fig. S2a - d). Although radicle emergence was observed in some seeds, the seedlings failed to establish on G418-containing media (Fig. S2a-d). These results suggest that the transgene was not functionally expressed at a level sufficient to confer G418 resistance.

### Confirmation of haploid nature of *OsBBM2*-ee and *OsBBM3*-ee progeny

Putative haploid plants identified during progeny screening were subjected to flow-cytometric analysis of nuclear DNA content. Nuclei isolated from leaf tissue of wild-type Kitaake plants and diploid transgenic siblings were analyzed in parallel as a ploidy reference (Fig. 1a and 1b). Compared with the peak in wild-type diploid controls and diploid siblings, the primary nuclear peak of the putative haploids occurred at approximately half the fluorescence intensity, consistent with 1C DNA content expected for haploid chromosome complement (Fig. 1a and 1b). Thus, flow cytometry confirmed the haploid nature of progeny plants recovered from the *OsBBM2*-ee and *OsBBM3*-ee lines.

**Fig. 1.**
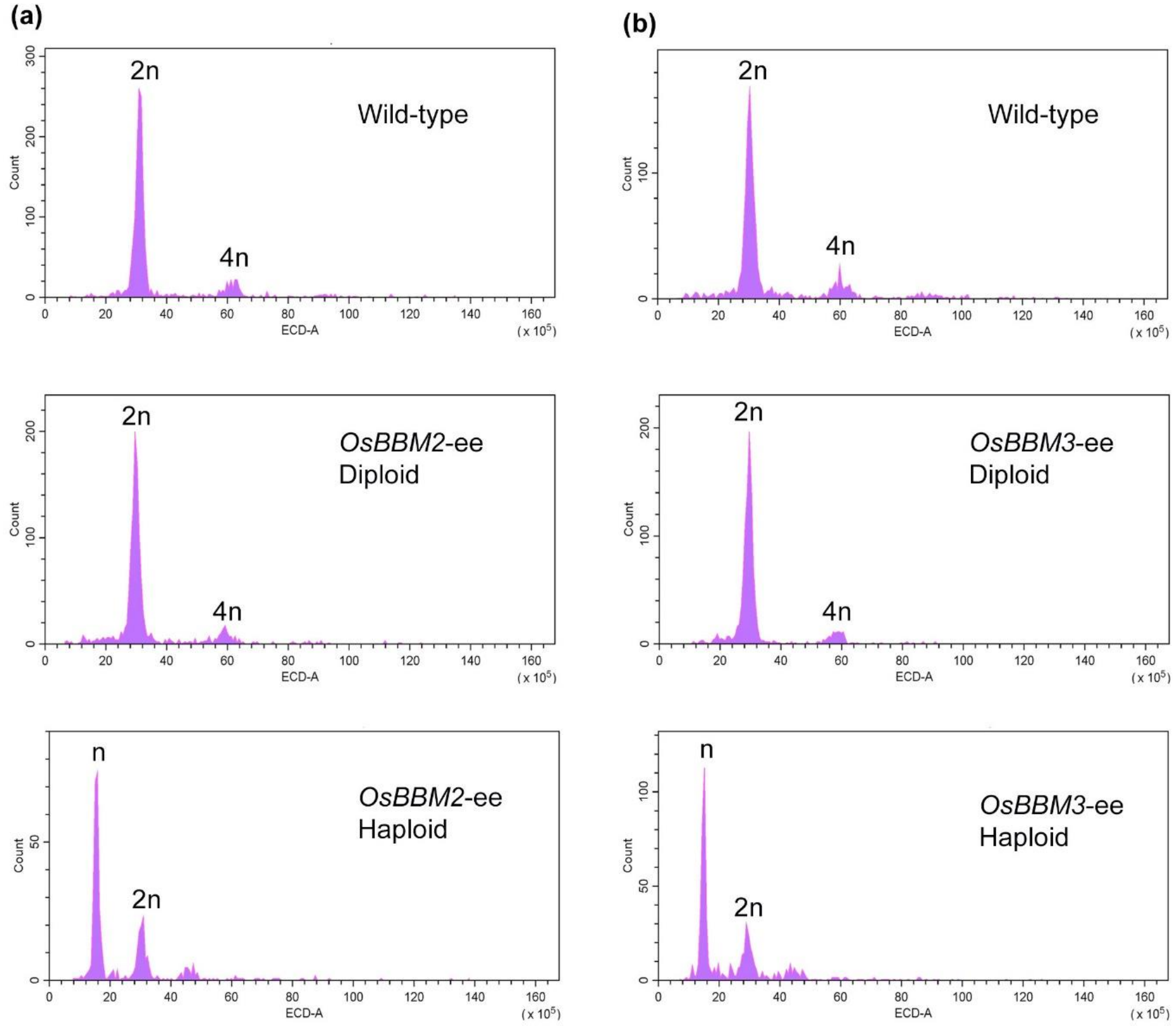
Flow-cytometric confirmation of haploid progeny produced by *OsBBM2*-ee and *OsBBM3*-ee lines. Representative nuclear DNA-content histograms obtained from leaf tissue of wild-type Kitaake plants (top), diploid transgenic progeny (middle), and haploid progeny (bottom) recovered from **(a)** *OsBBM2*-ee and **(b)** *OsBBM3*-ee lines. In total, 58 putative haploid progeny were analyzed by flow cytometry: 30 plants from five independent haploid-producing *OsBBM2*-ee lines and 28 plants from five independent haploid-producing *OsBBM3*-ee lines. Wild-type Kitaake plants and diploid transgenic siblings analyzed in parallel served as diploid references. Wild-type and diploid samples displayed major peaks corresponding to 2n DNA-content, whereas the major peak in haploid progeny occurred at approximately half the corresponding fluorescence intensity, consistent with haploid (n) DNA content. ECD-A, fluorescence-signal area; Count, number of nuclei analyzed.

### *OsBBM2-ee* and *OsBBM3-ee* derived haploids exhibit characteristic haploid morphology

The flow-cytometry-confirmed haploids were grown until they reached the reproductive stage. Haploid plants derived from both *OsBBM2*-ee and *OsBBM3*-ee lines could be readily distinguished from diploid Kitaake plants and diploid transgenic siblings by their reduced vegetative growth (Fig. 2a and 2b). At maturity, the haploids were markedly dwarf, with shorter and narrower leaves, and had more compact overall architecture than the corresponding diploid plants (Fig. 2a and 2b). Haploid plants also produced shorter panicles than the diploid controls (Fig. 2c). Diploid transgenic siblings were morphologically comparable to wild-type Kitaake (Fig. 2a and 2b), indicating that the reduced growth phenotype was associated with haploidy rather than with the presence of the transgene.

**Fig. 2.**
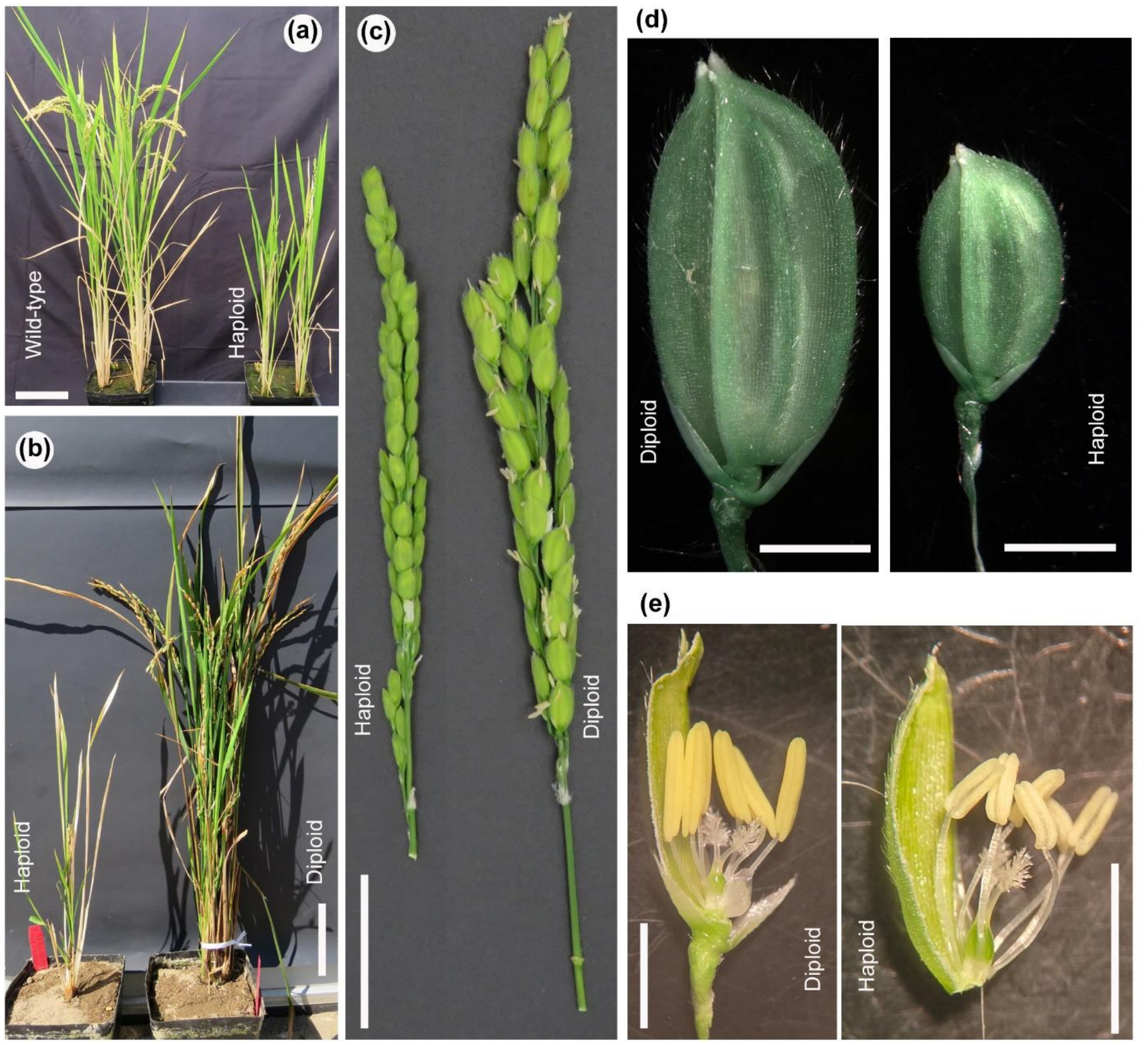
Morphological characteristics of haploid progeny produced by *OsBBM2*-ee and *OsBBM3*-ee lines. **(a)** Representative mature wild-type diploid controls (left) and haploid T1 plants recovered from *OsBBM2*-ee lines (right). **(b)** Representative mature haploid T1 plant (left) and its diploid sibling (right), recovered from *OsBBM3*-ee lines. Haploids show a reduced height and more compact architecture than diploids. **(c)** Panicles from haploid (left) and diploid (right) plants. Diploid florets show anthesis and stamen emergence, whereas stamen emergence is not observed in haploid florets. **(d)** Spikelets from diploid (left) and haploid (right) plants. Haploid spikelets are smaller than diploid spikelets. **(e)** Dissected florets from diploid (left) and haploid (right) plants. Diploid anthers were pale yellow and dehiscent, whereas haploid anthers were off-white and indehiscent. Scale bars: **(a)** and **(b)** 10 cm, **(c)** 2 cm, **(d)** and **(e)** 2 mm.

Differences were also evident in the reproductive structures. The panicles, spikelets, and floral organs of the haploid plants were smaller than those of diploid plants (Fig. 2c-2e). Haploid anthers were indehiscent and off-white, whereas diploid anthers were pale yellow and dehiscent (Fig. 2c and 2e). Thus, the nuclear DNA-content measurements and the characteristic whole-plant and floral phenotypes independently verified the haploid status of the recovered progeny. Collectively, these results demonstrate that both *OsBBM2* and *OsBBM3* can initiate parthenogenetic embryo development when expressed in the rice egg cells. Together with previous demonstrations for *OsBBM1* and *OsBBM4* (Khanday et al. 2019; Wei et al. 2023), these findings establish that parthenogenesis-inducing competence is shared among the embryogenic rice *BBM* paralogs and is not restricted to only *OsBBM1* and *OsBBM4*.

### Parental origin of twins and haploid progeny

To determine the parental origin of the haploid and twin seedlings, we crossed *pDD45::OsBBM2* line 10 as the female parent with homozygous *OsBBM1-GR* plants as the pollen donor (see materials and methods). The 38 seeds recovered from the crosses produced five twins, one triplet, eight single haploids, and 24 single diploids. The triplet consisted of two haploid seedlings and one diploid seedling. Of the five twin pairs, three comprised one haploid and one diploid seedling, whereas the remaining two consisted of two haploid seedlings. Both seedlings of two haploid-diploid and one haploid–haploid twin, together with two single haploids and two single diploids, were genotyped for the paternally inherited *GR* marker. All four diploid seedlings analyzed were positive for the *GR* marker, whereas none of the six haploid seedlings produced a *GR*-specific amplicon (Fig. 3). This marker pattern demonstrates that the haploids induced by egg-cell-specific expression of *OsBBM2* were maternally derived.

**Fig. 3.**
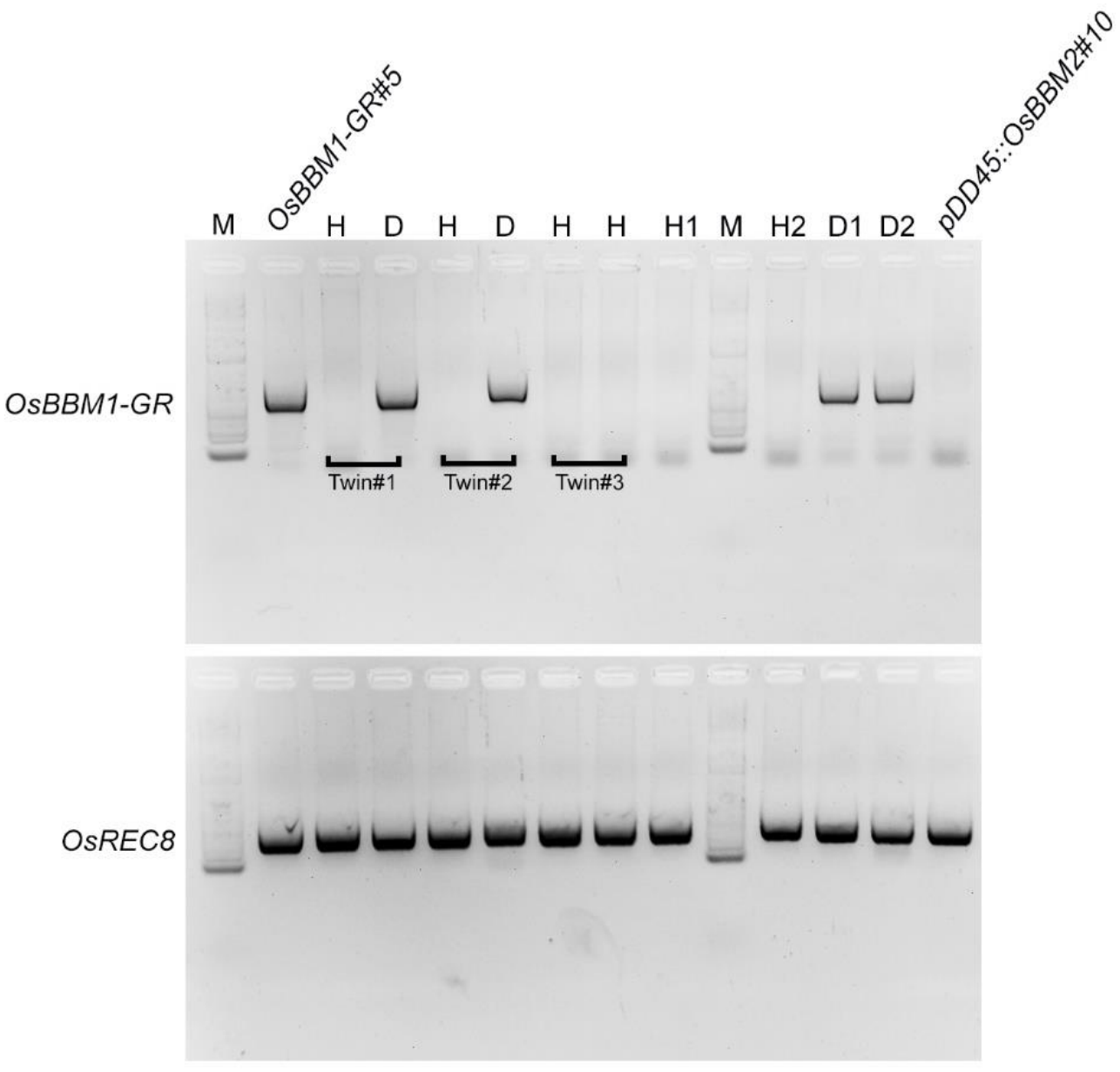
Confirmation of the maternal origin of *OsBBM2*-induced haploid progeny. Progeny obtained by crossing *pDD45::OsBBM2*#10 as the female parent with homozygous *OsBBM1-GR#5* plants as the pollen donor were genotyped for the paternally inherited *GR* marker (upper panel). Amplification of the endogenous *OsREC8* gene served as an internal control (lower panel). Twins 1 and 2 each consisted of one haploid (H) and one diploid (D) seedling, whereas Twin 3 comprised two haploid seedlings. H1 and H2 represent single haploid progeny, and D1 and D2 represent single diploid progeny. The *GR* marker was detected in all diploid seedlings but was absent from all haploid seedlings, confirming their maternal origin. *OsBBM1-GR* #5 and *pDD45::OsBBM2*#10 served as positive and negative controls, respectively. M, DNA size marker.

## Discussion

In this study, we demonstrate that egg-cell-specific expression of either *OsBBM2* or *OsBBM3* is sufficient to induce haploid formation in rice. Haploid progeny were recovered from five of the ten evaluable *OsBBM2*-ee lines and five of the seven evaluable *OsBBM3*-ee lines, with the best-performing lines producing haploids at roughly 25 - 28% frequencies. These frequencies are comparable to those observed for *OsBBM1* (Khanday et al. 2019) and substantially higher than the 3.2% reported for *OsBBM4* (Wei et al. 2023). Because haploids were recovered from multiple independent transformation events for both constructs, it is unlikely to be a result of a unique insertion event. Moreover, the huge variation in haploid induction frequency among lines, together with the absence of haploids from several lines, indicates that the penetrance of parthenogenesis is strongly influenced by transgene context.

These findings expand the current model of BBM-mediated embryo initiation in rice. Paternally delivered *OsBBMs* have been shown to promote early zygotic development, whereas ectopic expression of *OsBBM1* in the egg cell can initiate embryogenesis without fertilization (Khanday et al. 2019, 2023). Genetic and molecular evidence further indicates that *OsBBM1, OsBBM2*, and *OsBBM3* have overlapping functions during early embryogenesis (Khanday et al. 2019; Akter et al. 2025). Our results provide functional evidence that *OsBBM2* and *OsBBM3* possess the capacity to initiate haploid development when expressed in the unfertilized egg cell. By establishing the parthenogenetic capacity of *OsBBM2* and *OsBBM3*, this study provides useful alternatives to *OsBBM1* and *OsBBM4* and expands the repertoire of rice *BBM* genes available for synthetic apomixis applications.

The absence of the paternal *GR* marker from all haploids, together with its presence in the diploid progeny (Fig. 3), confirms their maternal origin and supports direct parthenogenetic embryo initiation rather than paternal chromosome elimination. The recovery of haploid-diploid twins and mixed-ploidy triplets further indicates that *Os*BBM-induced parthenogenesis can occur alongside normal fertilization within the same seed, resulting in polyembryony.

Previous findings suggested that, among the four rice *BBM* genes, only *OsBBM1* and *OsBBM4* have haploid induction capacity, whereas *OsBBM2* and *OsBBM3* were reported to be incapable of inducing parthenogenesis (Wei et al. 2023). Our study; however, recovered haploids from several independent *OsBBM2*-ee and *OsBBM3*-ee lines. Thus, the earlier negative results should not be interpreted as evidence that *OsBBM2* and *OsBBM3* are intrinsically unable to induce parthenogenesis. One possible explanation for the contrasting results is variation in the *OsBBM2* and *OsBBM3* coding sequences used for egg-cell expression. Wei et al. (2023) did not report the complete coding sequences or specify the source material used to amplify them. However, the *OsBBM2* and *OsBBM3* protein sequences shown in their supplementary alignment match the MSU Nipponbare models. The coding sequences used in the present study were amplified from Kitaake embryo cDNAs and verified by sequencing. Both sequences contain a 9-nt microexon whose inclusion produces a Val–Tyr–Leu (VYL) tripeptide within the first AP2 DNA-binding domain (Fig. S3). Comparison of these sequences with the alignment of Wei et al. (2023) shows that *OsBBM2* sequence lacks the microexon-derived VYL tripeptide, whereas *OsBBM3* uses an alternative exon boundary that produces Val–Leu–Ile (VLI) instead of VYL (Fig. S3). These observations indicate that the differences arise from different transcript annotations or alternative splicing rather than fixed polymorphisms between Kitaake and Nipponbare. Because these residues are located within the first AP2 DNA-binding domain, variation at this site could influence DNA binding or transcriptional activity and may have contributed to the different capacities of these proteins to induce parthenogenesis. However, this hypothesis needs further verification with reciprocal deletion, substitution or restoration of the 9-nucleotide regions.

Further, differences in construct architecture, transgene expression level or timing, insertion position, copy number, and potentially epigenetic state could also account for the contrasting outcomes. The substantial line-to-line variation observed in this study, with haploid induction frequencies ranging from 0 to 28 % (Table 1 and 2), further supports a strong influence of transgene expression and insertion context on parthenogenesis induction. Unless the four *OsBBM* paralogs are compared at identical expression levels and equivalent genomic positions, it is difficult to decipher and rank their intrinsic parthenogenetic capabilities quantitatively. Nevertheless, our data demonstrate that egg-cell-specific expression of *OsBBM2* or *OsBBM3* is sufficient to induce haploid progeny under the tested conditions. These results are also consistent with evidence that the capacity of BBM proteins to initiate embryogenesis is broadly conserved across species (reviewed in Reed et al. 2025). Egg-cell-specific expression of *BBM* genes from several other species are able to induce parthenogenesis (Conner et al. 2017; Zhang et al. 2020; Chen et al. 2022; Chahal et al. 2022; Qi et al. 2023; Skinner et al. 2023; Song et al. 2025).

Embryonic development was not examined histologically in this study. Therefore, although the recovered haploid and diploid progeny completed embryogenesis and germinated, we cannot exclude transient embryonic abnormalities or determine whether developmental defects contributed to the failure of some seeds to produce established seedlings. Detailed embryonic phenotyping will be required to address these possibilities.

In conclusion, this study establishes that *OsBBM2* and *OsBBM3*, like *OsBBM1* and *OsBBM4*, can induce parthenogenesis and generate haploid progeny when expressed in egg cells. These findings reconcile genetic evidence for functional redundancy among rice *BBM* paralogs with the contrasting outcomes of earlier ectopic-expression studies (Khanday et al., 2019; 2023; Wei et al. 2023), demonstrating that the previously reported lack of haploid induction capacity of *OsBBM2* and *OsBBM3* does not reflect an intrinsic inability to initiate embryogenesis. Our results show that *OsBBM2* and *OsBBM3* can achieve haploid induction frequencies comparable to those reported for *OsBBM1* and substantially higher than those reported for *OsBBM4*. Collectively, our results establish parthenogenesis-inducing competence as a shared property of the rice *BBM* family and expand the genetic toolkit available for haploid breeding, engineering synthetic apomixis and clonal seed production in rice.

## Supporting information

Supplementary File Iqbal et al

## Acknowledgements

We thank the staff of the UC Davis Flow Cytometry Shared Resource (FCSR) facility for their assistance with flow cytometry analysis.

## Author contributions

IK conceived, designed, and supervised the research; cloned the *OsBBM2* and *OsBBM3* genes; and generated the egg-cell-specific expression constructs. M-JC and GA performed the rice transformations. RI, AJR-C, and RP performed genotyping, seed germination assays, haploid screening, microscopy, and flow cytometry experiments. IK wrote the manuscript with input from the other authors. All authors read and approved the final manuscript.

