## Supplementary File Iqbal et al for "Egg-cell-specific expression of *OsBBM2* and *OsBBM3* reveals a conserved capacity to induce parthenogenesis among rice *BBM* paralogs"

**Fig. S1**

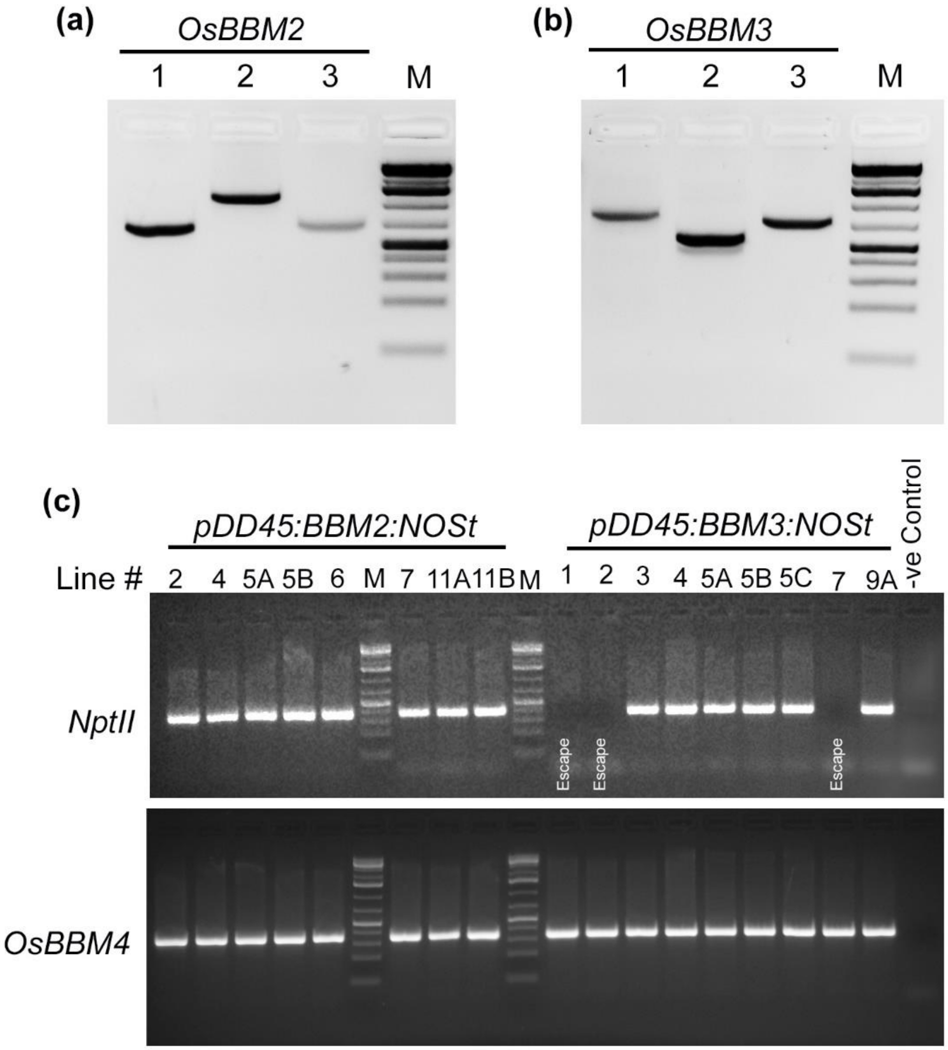


**Fig. S1** Amplification of *OsBBM2* and *OsBBM3* coding sequences and confirmation of T0 transgenic lines. **(a, b)** Agarose gel electrophoresis of three PCR amplicons used to clone the coding sequences of *OsBBM2* **(a)** and *OsBBM3* **(b)**. **(c)** PCR genotyping of independent T0 lines generated using the *pDD45::OsBBM2* and *pDD45::OsBBM3* constructs. Transgene presence was assessed using *NptII*-specific primers (upper panel), whereas amplification of the endogenous *OsBBM4* gene served as an internal control for genomic DNA quality (lower panel). Samples lacking an *NptII* amplicon but positive for *OsBBM4* were classified as transformation escapes. M, DNA size marker. T0 line numbers are indicated above the corresponding lanes.

**Fig. S2**

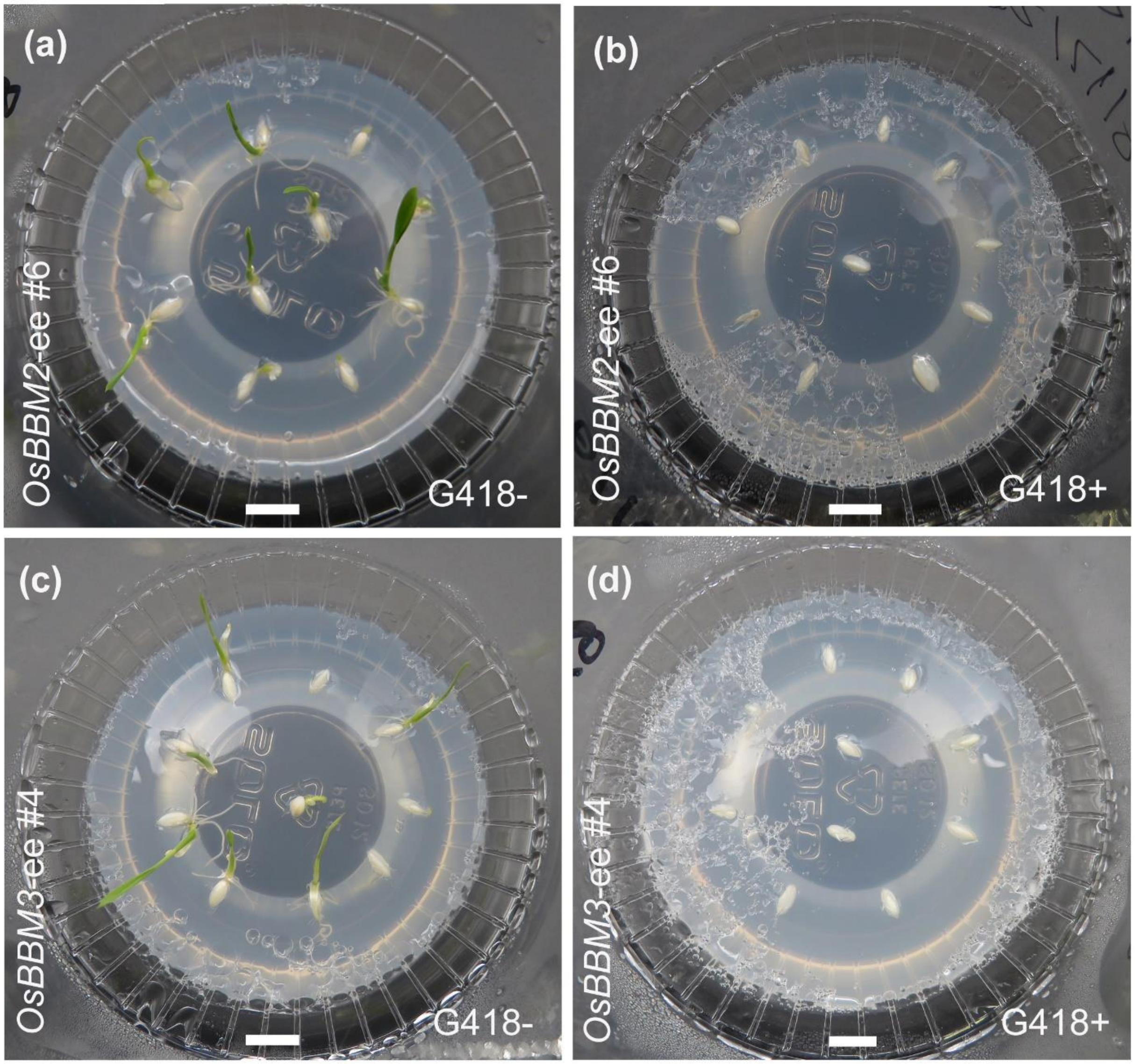


**Fig. S2** Transgene silencing in *OsBBM2*-ee and *OsBBM3*-ee lines. Representative T1 seeds from *OsBBM2*-ee line 6 **(a, b)** and *OsBBM3*-ee line 4 **(c, d)** germinated on half-strength MS medium with or without G418. The seeds can germinate on media without G418 **(a, c)** but fail to germinate when cultured on media supplemented with G418 **(b, d)**. On G418-containing medium, although radicle emergence was observed in some seeds, no root or shoot growth was observed, indicating that the progeny of both lines from both genotypes were not resistant to G418. Scale bars, 1 cm.

### Fig. S3

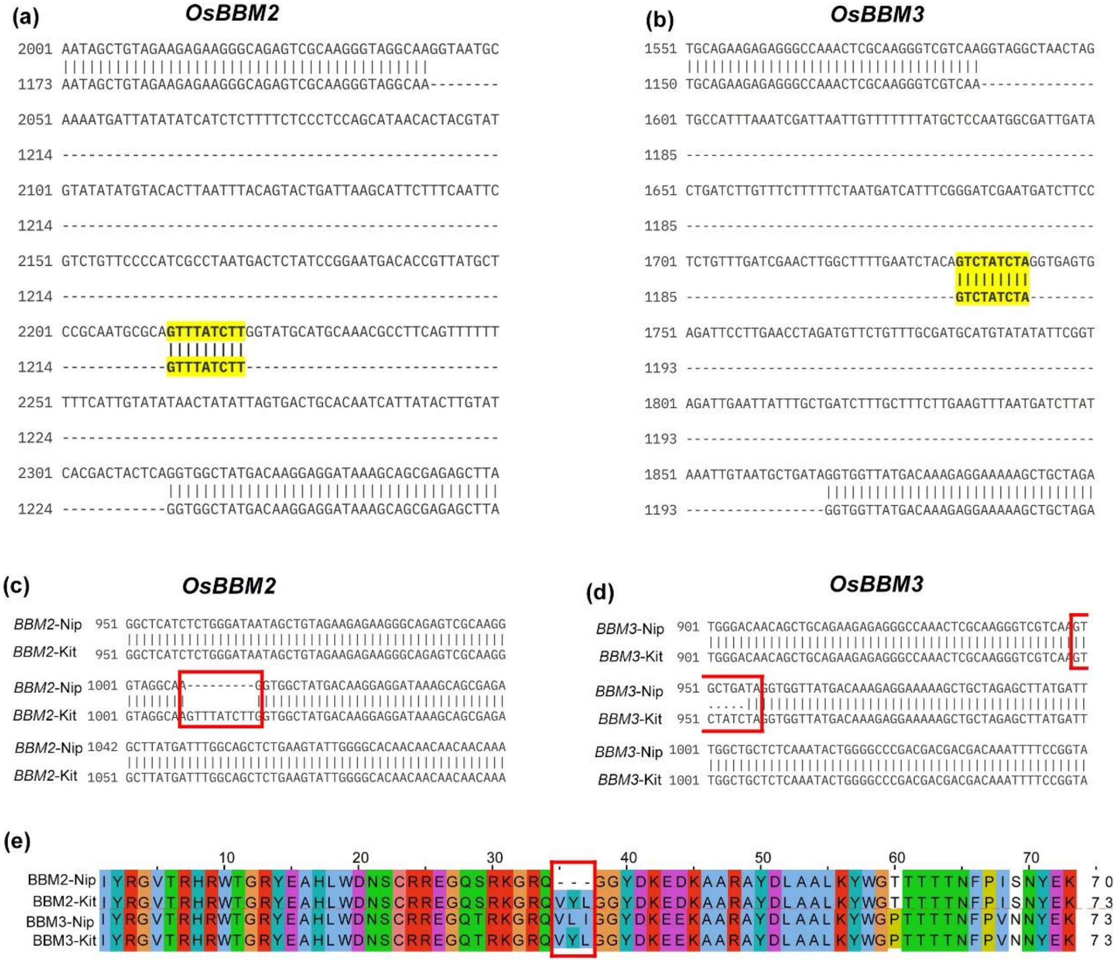


**Fig. S3** Sequence comparison of the 9-nt microexon region of *OsBBM2* and *OsBBM3* in Kitaake and Nipponbare. **(a, b)** Alignments of the Kitaake genomic and cDNA sequences surrounding the 9-nt microexons in *OsBBM2* **(a)** and *OsBBM3* **(b)**. The microexon sequences, highlighted in yellow, are retained in the corresponding cDNAs. **(c, d)** Alignments of Nipponbare and Kitaake coding sequences surrounding the corresponding regions in *OsBBM2* **(c)** and *OsBBM3* **(d)**. Red boxes indicate the sequence differences. The Kitaake *OsBBM2* coding sequence contains the 9-nt sequence GTTTATCTT, which is absent from the Nipponbare sequence, whereas the corresponding 9-nt sequences in *OsBBM3* are GTCTATCTA in Kitaake and GTGCTGATA in Nipponbare. **(e)** Alignment of the first AP2 DNA-binding repeats of the Nipponbare and Kitaake *Os*BBM2 and *Os*BBM3 proteins. Inclusion of the 9-nt microexon introduces a Val–Tyr–Leu (VYL) tripeptide in both Kitaake proteins, as indicated by the red box. The corresponding Nipponbare sequences shown in the alignment lack these residues in *Os*BBM2 and contain Val–Leu–Ile (VLI) in *Os*BBM3. Nip, Nipponbare; Kit, Kitaake.

**Supplementary Table 1.** Sequences of various primers used in this study.

| **Gene** | **Primer** |
| --- | --- |
| *BBM2* F1 | TCAGCTTCTTCTCCCCCTGA |
| *BBM2* R1 | CGCGTCGGTGCTCATCT |
| *BBM2* F2 | TCTCCATGATCAAGACCTGGC |
| *BBM2* R2 | GGTGGTGGTGGTGGTACGA |
| *BBM2* F3 | TGACATGAGCCGCTACGAC |
| *BBM2* R3 | CCTGTTGCTCCTCTTCATCGA |
| *BBM3* F1 | AATCATCAACCATGGCCACCATG |
| *BBM3* R1 | AACGTGTCGACGGACTTCCT |
| *BBM3* F2 | AGGAAGTCCGTCGACACGTT |
| *BBM3* R2 | AGCGCTGTCGAGGATGCT |
| *BBM3* F3 | AGCATCCTCGACAGCGCT |
| *BBM3* R3 | TTTTATGTGTCGTTCCAGACGCTGA |
| *BBM4* F | ATGCAAGATTCCGGTAGCTGC |
| *BBM4* R | GTTGAAAGCATCCATGACGCCATAG |
| *NptII* F | GCTATGACTGGGCACAACAGAC |
| *NptII* R | TCGATGCGATGTTTCGCTTGG |
| *BBM1*i F | CCTCGAGCAACTATGGTTCGCAGC |
| *GR* RT R | TCTTGTGAGACTCCTGCAGTG |
| *REC8* F | GCACTAAGGCTCTCCGGAATTCTC |
| *REC8* R | ATGGATCAAGGAGGAGGCACC |
